# Helicase-assisted CRISPR editing of a giant dinoflagellate genome establishes *sxtA4* as required for saxitoxin synthesis

**DOI:** 10.64898/2026.12.13.773625

**Authors:** Zhenfan Chen, Zhuoru Lin, Jinxiu Wang, Chang Guo, Chang Xu, Wenjiao Tang, Alexander Francoeur, Qiyu Zhao, Bo Zhao, Qi Li, Yuming Huang, Fanzhou Kong, Qingchun Zhang, Tian Yan, Senjie Lin, Rencheng Yu

## Abstract

Reverse genetics is now routine across the eukaryotic tree, yet many lineages remain untouched. Dinoflagellates are among the largest of these gaps. They are keystone marine primary producers, coral endosymbionts, and the agents of most toxic algal blooms, but their giant genomes, permanently condensed nucleosome-poor chromosomes, and extensive gene duplication have defeated every attempt at targeted editing, even as CRISPR became standard in co-occurring diatoms and green algae. Here we show that the limiting barrier is physical access to the target inside the dinoflagellate nucleus. Editing of the approximately 56-Gb genome in the bloom-forming, saxitoxin-producing dinoflagellate *Alexandrium catenella* occurred only when Cas12a ribonucleoproteins (RNPs) were co-delivered with the DNA helicase UvrD directly into individual nuclei by nanoscale microinjection. Neither cytosolic delivery nor nuclear delivery without UvrD yielded a detectable edit across a 240-fold range of RNP concentration, although viable cells were recovered under every condition. Under permissive conditions we disrupted *sxtA4*, present in more than 100 genomic copies, and recovered clonal lineages with background-corrected mutant read frequencies up to 71.1%. An edited strain showed markedly reduced cell-normalized *sxtA4* transcript abundance and approximately 900-fold lower cellular paralytic shellfish toxin content across eight sampling days, with no loss of thecate morphology, pigmentation or growth. These results establish UvrD-assisted nuclear CRISPR delivery as a crucial approach for editing genomes with unconventional chromatin, and provide the first direct genetic evidence that *sxtA4* is required for saxitoxin biosynthesis in a dinoflagellate.

## Introduction

CRISPR-based reverse genetics has become routine across the eukaryotic tree, but its reach is uneven in a way that tracks cell biology rather than biological importance. Among marine microalgae, editing is well established in green algae and diatoms (1–4), where transformation, editor expression and selection could be adapted from existing platforms. Dinoflagellates have gained no comparable access. They are diverse marine protists that act as primary producers, micrograzers and symbionts, include the endosymbionts that underpin coral reef ecosystems, and contain most harmful algal bloom species of public-health concern (5, 6). Despite this, no endogenous dinoflagellate gene has been edited, leaving one of the most ecologically consequential eukaryotic lineages without the tool that defines modern functional genetics.

The reasons are structural rather than incidental. Dinoflagellate nuclei depart from every well-characterized eukaryotic model: chromosomes are permanently condensed and nucleosome-poor, genomes span approximately 1 to 250 Gb, gene organization is unusual, many genes occur in tens to hundreds of copies, and much of the gene space remains unannotated (6–10). Neither genome size nor redundancy should be prohibitive on its own. Targeted mutagenesis of three homoeoalleles in the 17-Gb hexaploidy wheat genome produced heritable disease resistance (11); Cas9 achieved efficient mutagenesis in the approximately 32-Gb axolotl genome (12, 13); and 62 porcine endogenous retrovirus copies have been inactivated simultaneously (14). Dinoflagellates have nonetheless resisted. Standard algal transformation failed outright in *Symbiodinium microadriaticum* (15), and nuclear transgene expression has been achieved only in three divergent species, the early-branching *Oxyrrhis marina*, the athecate *Karlodinium veneficum* and the coral symbiont *Breviolum minutum* (1, 16, 17), none of them giant-genome bloom formers and none extended to an endogenous locus. This pattern points to a barrier that is neither genome size nor copy number, but something specific to how dinoflagellate chromatin presents a target.

That technical ceiling has constrained a specific and long-standing biological question. *Alexandrium catenella* has an approximately 56-Gb genome and produces saxitoxin, the neurotoxin responsible for paralytic shellfish poisoning (6, 18, 19). A biosynthetic pathway has been proposed from cyanobacterial homology and intermediate analysis (20), and the *sxtA4* aminotransferase domain has been tied to toxigenicity through sequence conservation, expression, and correlation between genomic copy number and toxin content across strains and populations (21–27). The *sxtA4* region can occur in tens to hundreds of copies per genome (21–23) and now serves as a standard molecular marker for toxic *Alexandrium* blooms. Every one of these lines of evidence is associative. Without the means to remove the gene in a toxin-producing dinoflagellate, its necessirty could be inferred but not demonstrated, and *Alexandrium* toxin biology has remained capped at the correlation.

Here we identify nuclear target access as the limiting constraint on dinoflagellate editing and remove it. We combined copy-aware crRNA design for the polymorphic multicopy *sxtA4* locus with nanoscale single-cell microinjection that delivers preassembled CRISPR–Cas12a ribonucleoproteins together with the DNA helicase UvrD into individual *A. catenella* nuclei. The selected crRNAs targeted more than 100 genomic copies of the *sxtA4* aminotransferase domain (20–24). A factorial comparison of delivery compartment, helicase co-delivery and RNP dose showed that editing required both nuclear delivery and UvrD; no other combination produced a detectable edit. Under these conditions we recovered clonal lineages carrying extensive disruption across the multicopy locus and used them to test *sxtA4* function directly in its native genomic context. The work therefore opens a genetically inaccessible lineage and, in the same step, coverts a long-standing association into a genetic result.

## Results

### Copy-aware target mapping resolves a polymorphic multicopy locus

Targeting *sxtA4* required resolving target heterogeneity across genomic copies rather than selecting a guide from a single consensus sequence. This copy-level design problem was embedded within the unusually numerous and condensed chromosome complement of the dinoflagellate nucleus. DAPI expansion microscopy revealed numerous condensed chromosome-like structures in the nucleus, consistent with unusual chromosome organization in other dinoflagellates (Fig. S1A). qPCR estimated approximately 120–200 copies per cell, and PacBio HiFi amplicon sequencing mapped the four *sxtA* domains while revealing extensive single-nucleotide variation across the *sxtA4* region (Fig. 1A,B and Fig. S1B,C). Previous population and strain comparisons linked *sxtA4* copy number to toxigenic potential, but they did not establish whether individual CRISPR targets were conserved across the copies present in one cell (21, 26). We therefore treated copy coverage as an explicit design variable.

**Figure 1.**
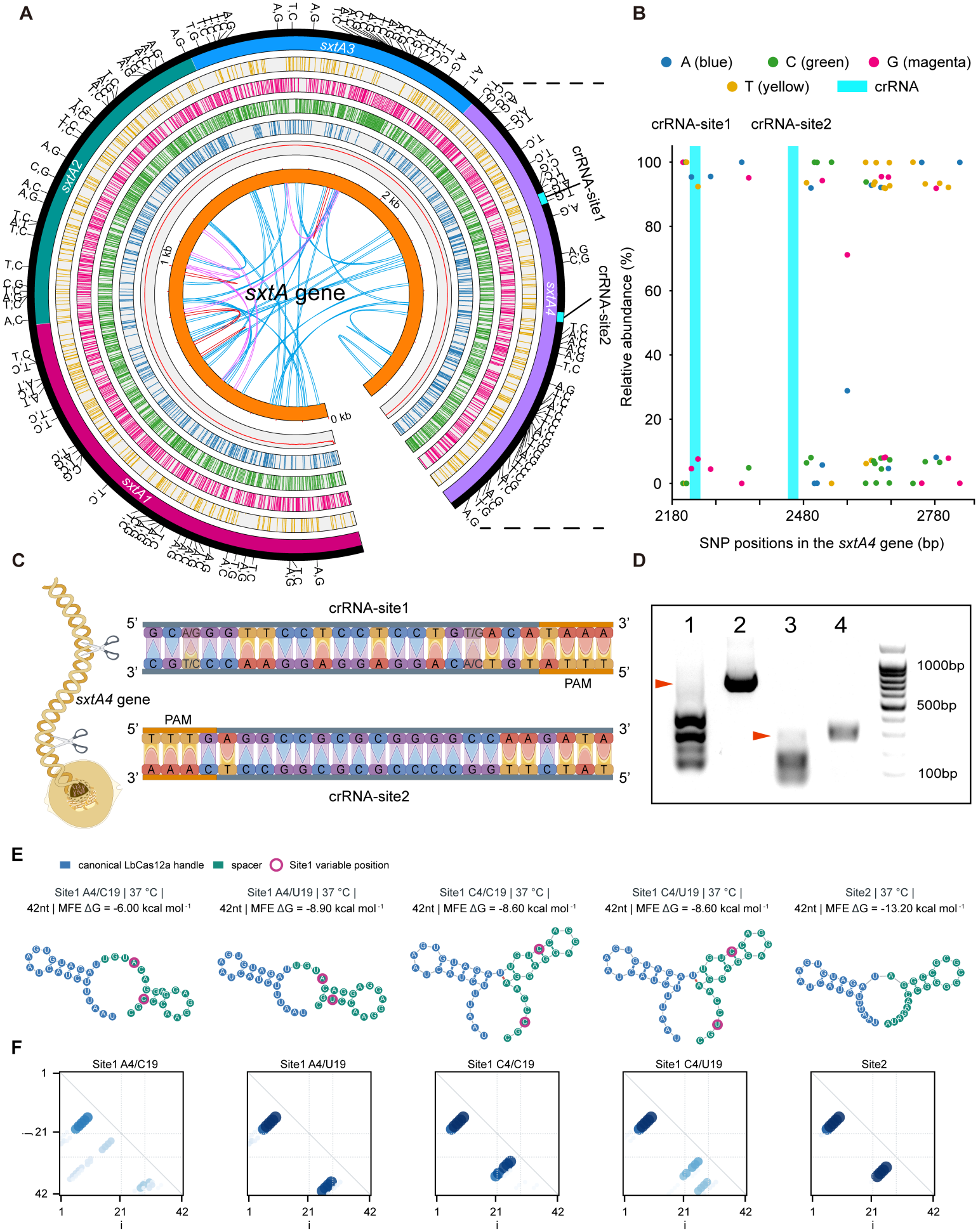
Copy-aware target design and predicted crRNA accessibility for multicopy *sxtA4* editing. **A**, Circular map of the approximately 3-kb *sxtA* region showing the four functional domains, sxtA1–*sxtA4*, and two crRNA target sites in *sxtA4*. Tracks, from inner to outer circles, show gene body, GC content, nucleotide composition, PacBio HiFi-supported single-nucleotide polymorphisms and crRNA positions. **B**, Relative nucleotide abundance at single-nucleotide polymorphism positions across *sxtA4*. Dots denote nucleotides and cyan bars mark the two crRNA target intervals. **C**, Sequence design of crRNA-site1 and crRNA-site2, showing PAMs, target strands and copy-variable positions. crRNA-site1 contains two degenerate positions and was expanded into four sequence variants for analysis. **D**, Representative target-region amplification and Cas12a cleavage products for the two crRNA sites. Lanes 1 and 3 show Cas12a cleavage reactions for crRNA-site2 and crRNA-site1, respectively. Lanes 2 and 4 show the corresponding target-DNA-only controls. Orange arrowheads indicate cleavage products. Molecular size markers are shown at right. **E**, Predicted minimum-free-energy structures of the 42-nucleotide mature free-crRNA models at 37 °C for the four crRNA-site1 sequence expansions and crRNA-site2. Minimum free-energy values are shown below each model. **F**, Base-pair probability dot plots for the same models. Upper triangles show pairing probabilities and lower triangles show minimum-free-energy structures. Predictions describe the free RNA and do not include Cas12a, target DNA, Mg^2+^ or chemical modifications. Source data are provided in Dataset S1.

We placed crRNA-site1 in a copy-variable interval containing two degenerate positions, at spacer positions 4 and 19, and expanded these positions into four sequence variants for analysis. The variants had 48–52% GC content. By contrast, crRNA-site2 targeted a more conserved 71.4%-GC interval (Fig. 1C). Both ribonucleoproteins (RNPs) cleaved their PCR targets *in vitro* (Fig. 1D). This paired design enabled a comparison between tolerance of copy-level sequence variation and performance at a conserved, GC-rich target, two constraints not captured by protospacer adjacent motif (PAM) presence alone (28, 29).

The guides also differed in predicted free-RNA accessibility. Across the four crRNA-site1 spacer models, seed positions 1–8 had average unpaired probabilities of 0.527–0.830 and opening penalties of 0.72–2.63 kcal mol^−1^. The corresponding values for crRNA-site2 were 0.499 and 8.47 kcal mol^−1^ (Fig. 1E,F and Fig. S1D–F). These calculations describe synthetic mature free-crRNA models. The contrasting spacer GC contents and predicted free-crRNA conformations therefore identified two non-exclusive candidate determinants of RNP activity. Both RNPs produced cleavage products in RNase-free water supplemented with 10 mM MgCl_2_, whereas cleavage was reduced in natural seawater (Fig. S1G). For crRNA-site2, cleavage was similarly inhibited in artificial seawater containing 3% (w/v) NaCl, indicating that seawater-level salinity alone was sufficient to suppress RNP activity under these conditions, without requiring other components of natural seawater. The different responses of crRNA-site1 and crRNA-site2 further suggest guide-dependent sensitivity to salinity. For cellular editing, the RNPs were instead delivered in RNase-free water. The approximately 100-fL injection volume minimized vehicle-volume perturbation and was compatible with viable-cell recovery. Thus, guide sequence, copy compatibility, crRNA conformation and salinity remained distinct design variables for subsequent cellular gene editing.

### Nanoscale microinjection enables CRISPR delivery without fatally damaging cells

We next optimized physical access to individual *A. catenella* cells (Fig. 2A). Tips of approximately 500 nm frequently deformed cells and caused cytoplasmic leakage, whereas approximately 50-nm tips preserved morphology during penetration (Fig. 2B,C and Movie S1). Microinjection with the smaller tip induced transient dormancy, followed by germination into viable vegetative cells. Across three independent batches, mean viable-cell recovery was 58.3% with 50-nm tips but 2.1% with 500-nm tips (Fig. 2D).

**Figure 2.**
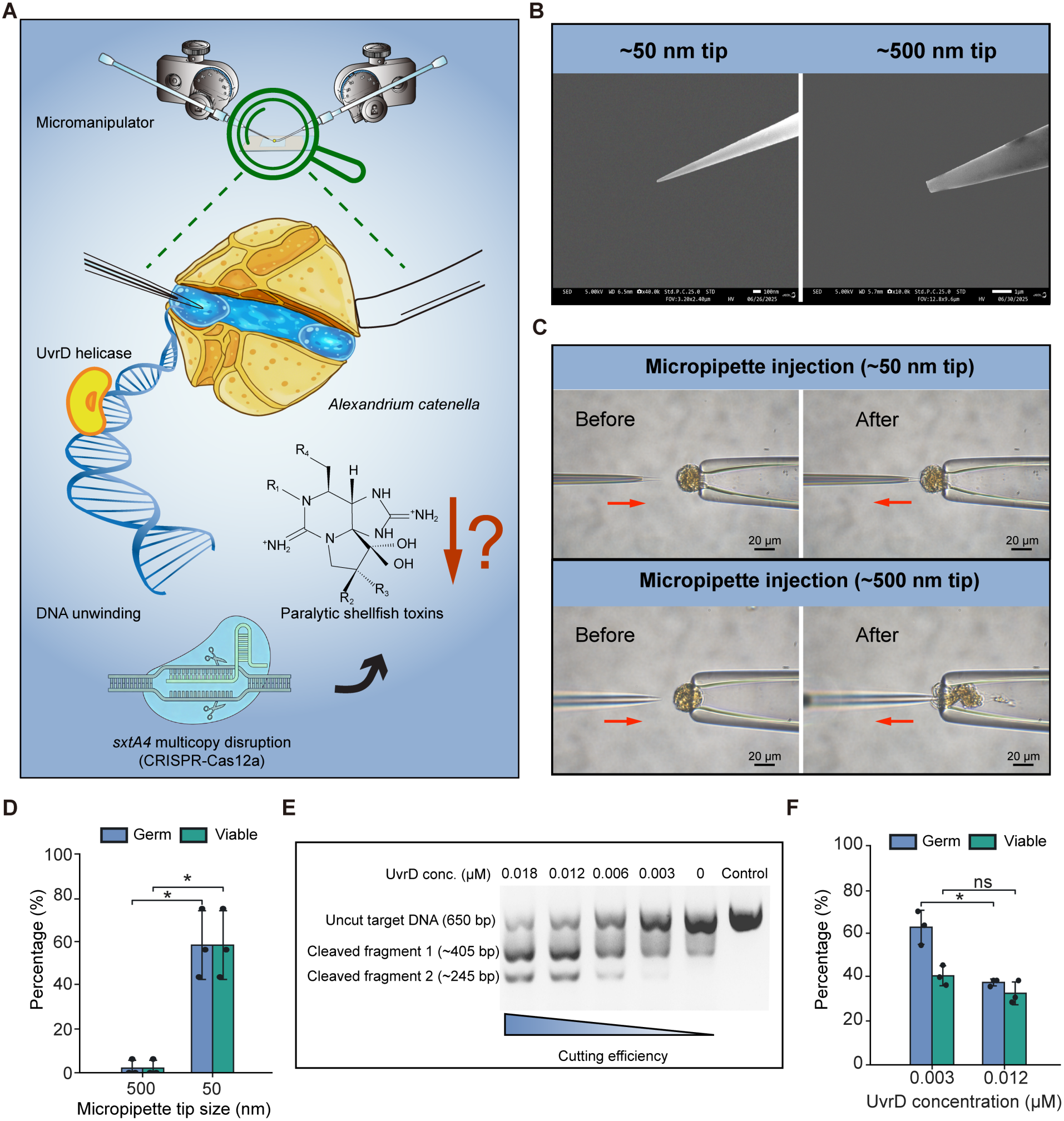
Nanoscale microinjection and UvrD optimization for CRISPR delivery in *A. catenella*. **A**, Schematic of single-cell nuclear microinjection of Cas12a RNPs with UvrD helicase to target the multicopy *sxtA4* locus in *A. catenella*. **B**, SEM images of micropipettes with approximately 50-nm and 500-nm tips. **C**, Representative bright-field images before and after cell penetration with the indicated tips. Scale bars, 20 μm. **D**, Germination and viable-cell recovery after microinjection with 500-nm or 50-nm tips. Bars show mean ± s.d. Points denote independent batches. n = 3 batches, 16 cells per batch. **E**, In vitro cleavage of a 650-bp *sxtA4* target in the presence of the indicated UvrD concentrations, yielding approximately 405-bp and 245-bp fragments. **F**, Germination and viable-cell recovery after microinjection with 0.003 or 0.012 μM UvrD. Bars show mean ± s.d. Points denote independent batches. n = 3 batches, 10–14 cells per batch. For D and F, two-sided Welch t-tests were used. *P < 0.05. ns, not significant. Source data are provided in Dataset S2.

We then optimized the concentration of UvrD helicase, reasoning that it could promote local duplex unwinding and facilitate Cas12a access within the compact dinoflagellate nucleus (30). *In vitro* Cas12a cleavage increased with UvrD and plateaued at 0.012 µM, while microinjection with either 0.003 or 0.012 µM UvrD retained germination and viable-cell recovery (Fig. 2E,F). We selected 0.012 µM for editing experiments because it combined the cleavage plateau with recoverable cells. UvrD is a DNA helicase with well-defined duplex-unwinding activity, but these assays do not establish whether it acts on chromatin, the RNP target or another substrate after nuclear delivery (30).

This delivery architecture differs from established microalgal editing platforms, which generally rely on species-specific transformation, editor expression and selection, or on biolistic RNP delivery in tractable diatoms (1–4). Direct nuclear microinjection instead placed a preassembled RNP into a visually identified compartment and allowed each injected cell to be followed through recovery. Earlier dinoflagellate work achieved nuclear transgene expression in a few divergent species, but not sequence-verified endogenous editing in a giant genome (1, 16, 17). The nanoscale tip and recovery regime therefore supplied the physical access needed to test editing without first establishing stable expression or selectable markers.

### UvrD is crucial to multicopy *sxtA4* editing

We next tested the conditions required to edit the high-copy *sxtA4* locus. Cytosolic and nuclear injections of Cas12a RNPs, with or without UvrD, were compared across Cas12a RNP concentrations of 5–1,200 nM (Fig. 3A). At least some viable cells were recovered under every tested condition, establishing a viability window across the delivery strategies and RNP concentrations (Fig. 3B–E). Within this window, however, editing was detected only when Cas12a RNPs and UvrD were delivered into the nucleus (Fig. 3F). Neither cytosolic delivery nor nuclear injection without UvrD produced detectable editing. Under UvrD-assisted nuclear delivery, edited-lineage recovery increased with RNP concentration and reached 16.7% of injected cells and 38.9% of viable cells at 1,200 nM. In comparison, our earlier Cas9 RNP microinjection study in unicellular alga *Euglena gracilis* did not incorporate UvrD and recovered one stable edited clone from 100 injected cells (31). As an euglenoid alga, *E. gracilis* has a large genome (∼2.37 Gb), and like dinoflagellates, its chromosomes are permanently condensed (32, 33). Despite technical differences between studies, direct nuclear RNP delivery with UvrD increased edited-lineage recovery to 16.7% of injected *A. catenella* cells, compared with 1.0% in *E. gracilis*.

**Figure 3.**
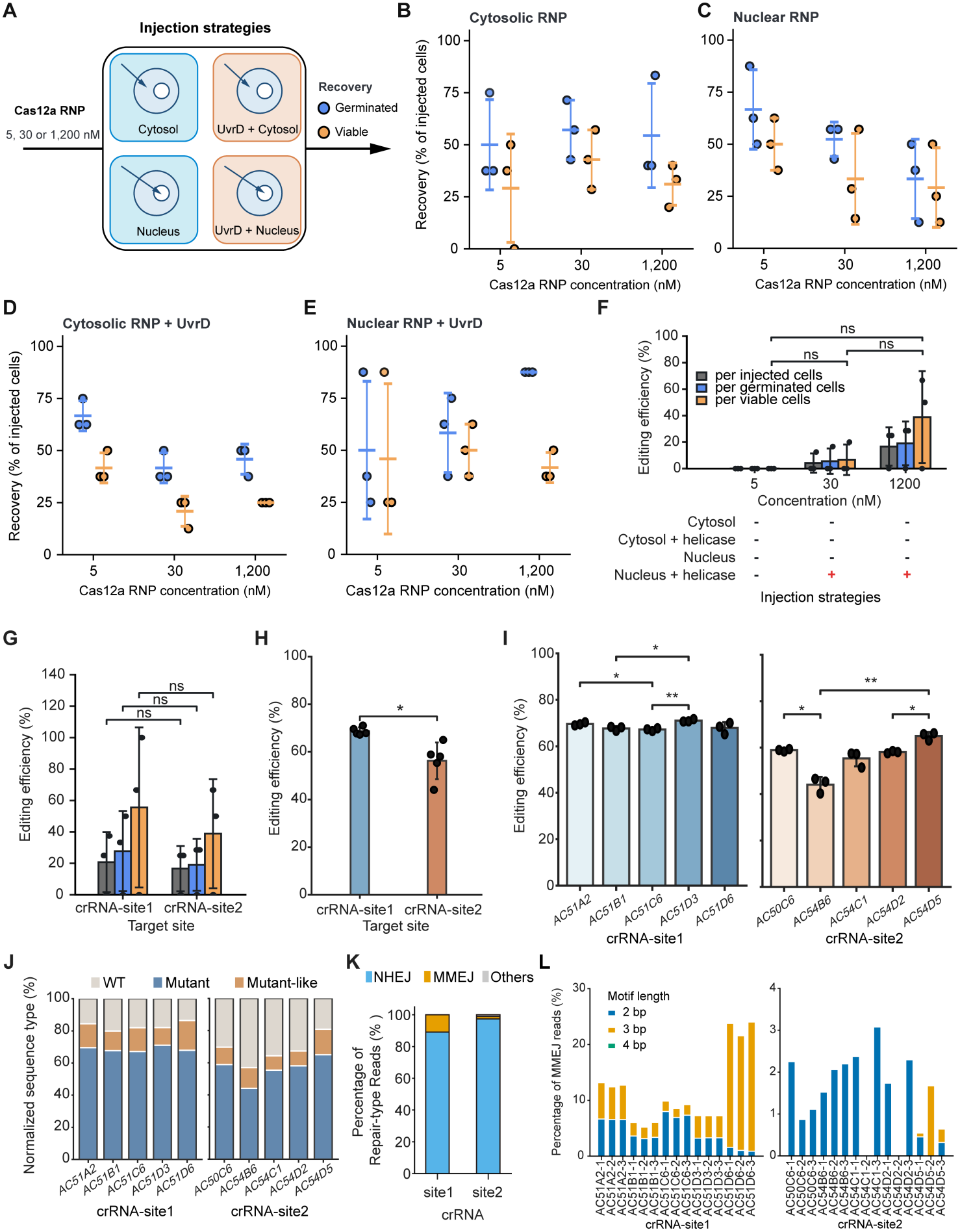
UvrD-assisted nuclear delivery enables multicopy *sxtA4* editing in *A. catenella*. **A**, Experimental design for cytosolic or nuclear delivery of Cas12a RNPs, with or without UvrD, at 5, 30 or 1,200 nM. **B–E**, Germination and viable-cell recovery after cytosolic delivery, nuclear delivery, UvrD-assisted cytosolic delivery and UvrD-assisted nuclear delivery, respectively. Blue bars show germinated cells and orange bars show viable cells. Small points denote independent cell sets, and bars show mean ± s.d. **F**, Edited-lineage recovery under the same conditions, normalized to injected, germinated or viable cells. Editing was detected only after UvrD-assisted nuclear delivery and increased with RNP dose. **G**, Editing recovery for crRNA-site1 and crRNA-site2 after UvrD-assisted nuclear delivery of 1,200 nM RNPs. **H**, Mean copy-level editing efficiency of recovered lineages. **I**, Editing efficiencies of individual lineages. **J**, Normalized proportions of wild-type, mutant-like and mutant reads. Mutant-like sequences were defined as reads containing at least one single-nucleotide polymorphism (≥1 SNP) relative to the corresponding crRNA target sequence. **K**, Aggregated junction classification showing NHEJ-like, MMEJ-like and other outcomes. **L**, Percentages of mutant reads carrying 2-, 3- or 4-bp microhomology motifs. For B–G, n = 3 independent cell sets. For H, n = 5 independently recovered lineages per target site. For I, n = 3 independent biological replicates per lineage. For F, one-way ANOVA was followed by Tukey HSD. For G and H, two-sided Welch t-tests were used. For I, Welch one-way ANOVA was followed by Games–Howell pairwise tests. Tukey HSD and Games–Howell pairwise P values control the family-wise error rate. Only significant pairwise comparisons are shown in I. ns, not significant. *P < 0.05, **P < 0.01. Source data are provided in Dataset S3.

At 1,200 nM RNP, crRNA-site1 and crRNA-site2 produced edited lineages with similar cell-level recovery (Fig. 3G). Deep amplicon sequencing revealed extensive disruption of the multicopy *sxtA4* locus, with background-corrected mutant sequence frequencies reaching 71.1% and averaging 68.7% for crRNA-site1 and 56.3% for crRNA-site2, reflecting the relative abundance of mutant alleles rather than the proportion of genomic copies edited. (Fig. 3H–J, Table S1). Deletions dominated mutant reads, and reference-position heat maps showed editing centered on the PAM-proximal protospacer (Fig. S2). Although crRNA-site1 showed a higher mean mutant frequency, edited-lineage recovery did not differ significantly between guides. With only two guides, the cellular outcomes could not separate the contributions of spacer GC content, free-crRNA conformation, target sequence and copy compatibility. These features therefore remained candidate determinants rather than validated predictors of cellular editing.

Mutant reads were classified by junction signature. NHEJ-like junctions, defined as target-disrupting indels without 2–4-bp microhomology, accounted for 89.1% of mutant reads at crRNA-site1 and 97.4% at crRNA-site2, whereas MMEJ-like junctions containing 2–4-bp microhomology were less frequent and target dependent (Fig. 3K,L). Phylogenetic, domain and structural analyses independently identified candidate LIG4, Ku70, Ku80 and PRKDC homologues in *A. catenella* and other dinoflagellates (Fig. S3). Thus, NHEJ-like repair signatures were the predominant observed repair outcome at both targets.

Across all lineages and controls, sequence alignments showed target-centered mutations at both crRNA sites only in the edited lineages, whereas the wild-type and Cas12a-only controls retained wild-type profiles (Figs. S4 and S5). The rapidly recovered crRNA-site2 mutant lineage AC54D2 was selected for downstream molecular and physiological analyses.

### *sxtA4* disruption attenuates toxin synthesis

Bright-field imaging showed that the edited strain retained the thecate morphology and visible nuclear organization of wild-type cells (Fig. 4A). It also maintained the characteristic dinoflagellate pigment profile, dominated by peridinin and chlorophyll *a*, with cell-normalized pigment contents comparable to wild type (Fig. 4B). Growth rates varied among experiments but showed no consistent reduction relative to wild type (Fig. 4C). Thus, extensive disruption of the multicopy *sxtA4* locus did not visibly compromise morphology, pigmentation or proliferation under the conditions tested.

**Figure 4.**
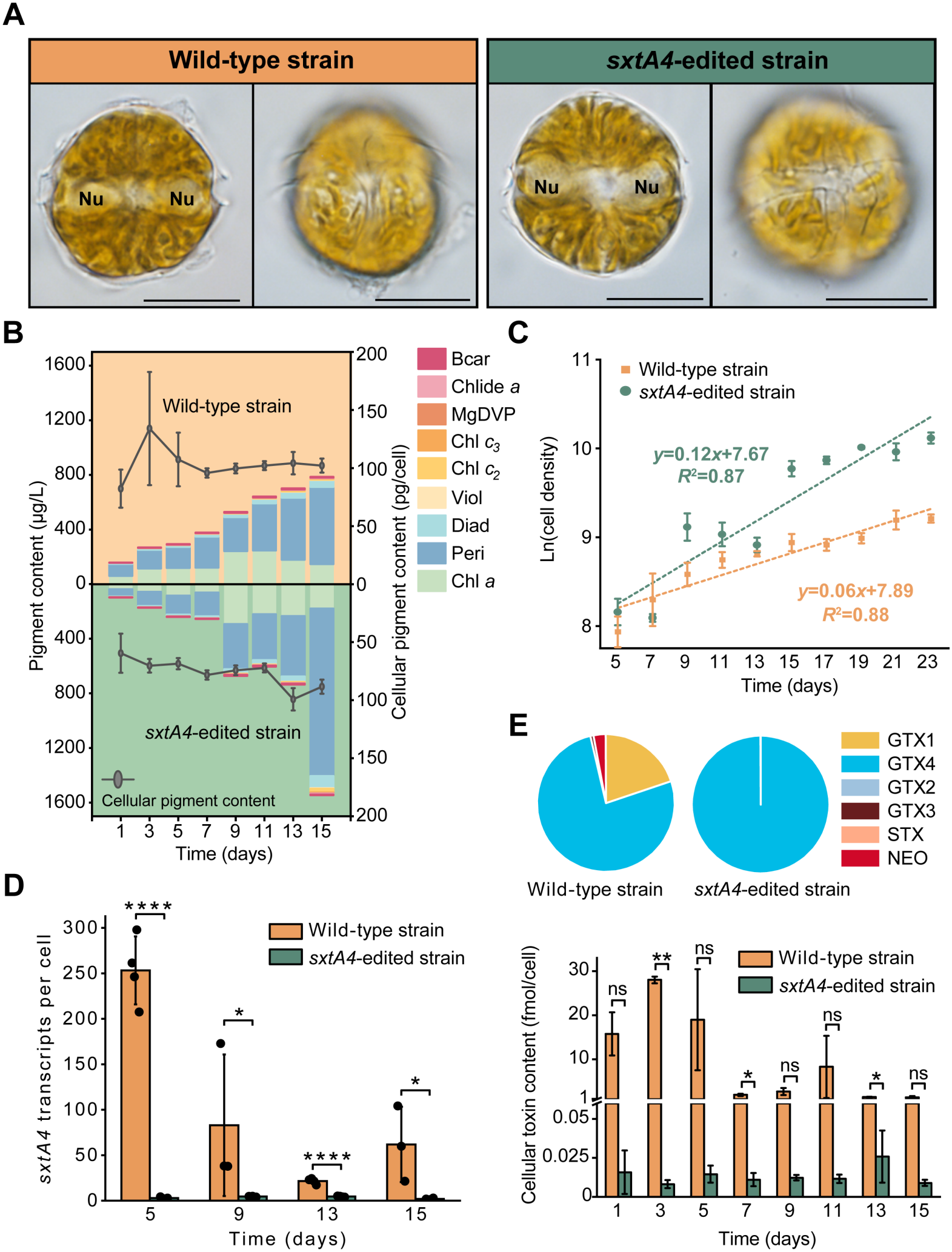
*sxtA4* editing reduces PST accumulation while preserving growth. **A**, Representative images of wild-type and *sxtA4*-edited *A. catenella* cells acquired by bright-field microscopy. Nu, nucleus. Scale bars, 10 μm. **B**, Pigment profiles of wild-type and edited strains over 15 d. Stacked bars show culture pigment concentrations, and points show cellular pigment content. **C**, Growth curves showing cell density after natural-log transformation for wild-type and edited strains. **D**, RT-qPCR *sxtA4* abundance per cell at the indicated time points. **E**, PST congener composition and total cellular toxin content in wild-type and edited strains. Bars and points show mean ± s.d. For B, C and E, n = 3 independent biological replicates per strain and time point. For D, n = 4 biological replicates at days 5 and 13 and n = 3 at days 9 and 15, after averaging technical replicates. Inferential comparisons were restricted to D and E. At each time point, strains were compared using two-sided Welch t-tests, with Holm adjustment applied separately to the four comparisons in D and the eight comparisons in E. Tests for D used log_10_-transformed transcript abundance, whereas untransformed values are plotted. Tests for E used untransformed toxin abundance. Stars denote Holm-adjusted P values: *P < 0.05, **P < 0.01 and ****P < 0.0001. ns, not significant. Source data are provided in Dataset S4.

*sxtA4* disruption markedly reduced transcript abundance and PST production. RT-qPCR showed that cell-normalized *sxtA4* transcript abundance was markedly lower in the edited strain than in wild type (Fig. 4D). PST production was also nearly abolished. Wild-type cells accumulated multiple PST congeners dominated by GTX4, whereas edited cells retained only trace GTX4 and no detectable other congeners. At each of eight sampling days, mean total cellular PST content in the edited strain was below 0.03 fmol cell^−1^, with a median wild-type-to-edited ratio of 473-fold (range, 57–3,439-fold). The arithmetic mean of the eight day-specific ratios was 886-fold (approximately 900-fold; Fig. 4E). These data show that extensive disruption of high-copy *sxtA4* depletes *sxtA4* transcripts and nearly eliminates PST production without obvious loss of viability or growth.

## Discussion

Reliable reverse genetics remains unavailable for many ecologically important lineages, and dinoflagellates have been among the most resistant (1, 15–17). Our results locate the reason. Giant genome size and high target multiplicity have each been surmounted elsewhere, in the approximately 32-Gb axolotl genome and in the simultaneous inactivation of 62 porcine endogenous retrovirus copies (12–14), and here they are combined in a single endogenous target without preventing recovery of edited clones. What did prevent editing was the absence of nuclear access: no edit was detected after cytosolic delivery, or after nuclear delivery of Cas12a RNPs without UvrD, across a 240-fold range of RNP concentration in which viable cells were recovered under every condition. Efficient disruption at two sequence-divergent targets further indicates that local polymorphism and high copy number are not themselves prohibitive once the nucleus is reached. We therefore propose that target accessibility within condensed, nuclesome-poor chromatin, rather than genome size, redundancy or nuclease chemistry, is the decisive variable for editing dinoflagellates, and a variable worth testing first in other organisms with unconventional chromatin. How UvrD produces this effect remains unreolsved: our assays do not establish whether it acts on chromatin, on the RNP-target complex, or on another substrate after nuclear delivery (30).

The mutational spectra reveal how endogenous DNA repair in the dinoflagellate nucleus enabled a direct genetic test of saxitoxin biosynthesis. Cas12a cleavage across more than 100 *sxtA4* copies would create a substantial burden of nuclear DNA double-strand breaks, yet edited cells remained viable and could be recovered as stable clonal lineages. NHEJ is a rapid, template-independent route for repairing double-strand breaks and preserving genome integrity, although its molecular composition and prevalence vary across eukaryotes (34–36). In *A. catenella*, NHEJ-like junctions accounted for 89.1% and 97.4% of mutant reads at the two targets, far exceeding MMEJ-like outcomes, while candidate homologs of LIG4, Ku70, Ku80 and PRKDC provided independent evidence for an endogenous end-joining system. These data identify NHEJ-like end joining as the predominant repair route among recovered mutants and provide a plausible mechanistic explanation for how cells survived extensive multicopy editing. Direct perturbation of the candidate repair factors will nevertheless be required to establish whether the responsible machinery is canonical NHEJ.

This repair-enabled recovery made it possible to test *sxtA4* function directly in its native dinoflagellate genomic context. Previously, the role of *sxtA* in PST production could only be inferred from sequence conservation and expression (20, 22–24, 27), and from copy-number variation and comparisons of toxic and non-toxic strains (21, 24–26). These studies established a strong association but did not directly perturb *sxtA4* in a toxin-producing dinoflagellate. In our study, extensive disruption of multicopy *sxtA4* markedly reduced cell-normalized *sxtA4* transcript abundance measured by RT-qPCR and reduced cellular PST content by an average of approximately 900-fold across eight day-specific ratios, leaving only trace GTX4. The magnitude and specificity of this response provide direct genetic evidence that *sxtA4* is required for PST biosynthesis in *A. catenella*. These findings move the role of *sxtA4* from sequence- and expression-based association to direct functional validation in a native toxin-producing dinoflagellate.

Beyond this functional validation, the toxin-attenuated strain provides a unique experimental platform for examining how reduced toxin production affects bloom physiology and ecology. Such studies are relevant because toxic *A. catenella* blooms threaten coastal ecosystems and human health (5, 19). *A. catenella* has a complex life cycle comprising planktonic vegetative cells and benthic resting cysts; compatible gametes can fuse and develop into diploid resting cysts (5). Although CRISPR editing of vegetative cells generated a strain with extremely low toxin content, the stability and inheritance of this phenotype require evaluation through serial propagation, cyst formation and germination, and cross-mating assays. These unresolved questions require further study before the stability or environmental behavior of the edited strain can be inferred. The CRISPR-mediated manipulation of toxigenic dinoflagellates therefore provides a contained research model for testing the ecological consequences of reduced toxin production.

In conclusion, helicase-assisted nuclear microinjection of Cas12a RNPs enabled disruption of a highly multicopy endogenous locus in the giant genome of *A. catenella*, to our knowledge the first targeted editing of an endogenous dinoflagellate gene. The resulting strains establish that *sxtA4* is required for saxitoxin biosynthesis, replacing more than a decade of correlative evidence with a direct genetic test. More generally, these experiments identify nuclear target access as the constraint that has kept this lineage genetically closed, and supply a concrete way to relieve it. Dinoflagellate gene function, in toxin production, photosymbiosis, bloom formation and the large fraction of dinoflagellate gene space with no assigned function, is now open to direct experimental test.

## Materials and Methods

### Algal culture

The dinoflagellate *Alexandrium catenella* strain MEL91 was established from a single cyst isolated by capillary picking from surface sediments near Qinhuangdao, Bohai Sea, China, and maintained at the Institute of Oceanology, Chinese Academy of Sciences, Qingdao, China. Axenic clones obtained by single-cell isolation were grown in 1-L Erlenmeyer flasks containing 500 mL sterile L1 medium filtered through a 0.22 µm membrane (37). Cultures were maintained at 18 ± 1°C under 12 h light and 12 h dark at 100 µmol photons m^−2^ s^−1^. Exponential-phase cells were used for chromosome imaging, *sxtA* polymorphism analysis and *sxtA4* copy-number quantification.

### Nuclear expansion microscopy and fluorescence imaging

Following Chen et al. (38), exponentially growing cells were gently centrifuged, washed in PBS and fixed for 15 min in 3% formaldehyde and 0.1% glutaraldehyde (Shanghai Macklin, China). Cells were anchored in 1% acrylamide and 0.7% formaldehyde for 2 h at 37°C, embedded in hydrogel containing 188 g L^−1^ sodium acrylate (Anhui Zesheng Technology, China), 100 g L^−1^ acrylamide, 1.0 g L^−1^ DHEBA (Sigma, USA), 2.5 g L^−1^ TEMED and 2.5 g L^−1^ ammonium persulfate, and polymerized for 1.5 h at 37°C. Acrylamide, TEMED and ammonium persulfate were from Shanghai Macklin, China. Gels were denatured in SDS (Sigma, USA), NaCl (Sinopharm Chemical Reagent, China) and Tris buffer (InvivoGen, USA), expanded in ultrapure water from a Milli-Q Reference system (Merck, Germany), stained with 5 mg L^−1^ DAPI (Sangon Biotech, China) for 30 min and imaged on a ZEISS LSM 900 confocal microscope (ZEISS, Germany) using 405 nm excitation and a 40× 0.95 NA ZEISS objective.

### Genomic DNA extraction

*A. catenella* cells were lysed in modified cetyltrimethylammonium bromide buffer (39) with proteinase K (Sangon Biotech, China), treated with RNase (Solarbio, China), extracted with chloroform and isoamyl alcohol (24:1, v/v; Macklin, China), precipitated with isopropanol, washed with 70% ethanol and dissolved in TE buffer. Isopropanol, ethanol and TE buffer were from Sangon Biotech, China. DNA concentration and purity were measured at 260 and 280 nm with a NanoDrop 2000 spectrophotometer (Thermo Fisher Scientific, USA), and DNA was stored at −20°C.

### *sxtA4* copy number quantification

A plasmid carrying one *sxtA4* fragment was diluted from 10^9^ to 1 copy µL^−1^ in RNase-free water (Takara, Japan) to generate qPCR standards. qPCR used a CFX96 real-time PCR system (Bio-Rad, USA), ChamQ Universal SYBR qPCR Master Mix (Vazyme, China) and primers 5′-CTGAGCAAGGCGTTCAATTC-3′ and 5′-TACAGATCGGCCCTGTGAAC-3′. Each 20 µL reaction contained 10 µL 2× Master Mix, 0.4 µL of each 10 µM primer, 2 µL template and 7.2 µL nuclease-free water (Takara, Japan). Cycling was 95°C for 30 s; 40 cycles of 95°C for 10 s and 55°C for 30 s; and a 60–95°C melting curve.

Cellular copy number was estimated from 1 × 10^3^, 5 × 10^3^ and 1 × 10^4^ cells, with three biological replicates per tier. DNA extracted by the modified CTAB protocol was eluted in 20 µL RNase-free water and diluted fourfold when above 200 ng µL^−1^. Reactions contained 1 µL diluted DNA, used the standard-curve primers and cycling conditions, and included technical triplicates and no-template controls. Copy number calculated from Ct values was corrected for dilution and normalized to cell number.

### *sxtA* polymorphism analysis

Ten-milliliter *A. catenella* aliquots (approximately 1.2 × 10^4^ cells mL^−1^) were collected on 0.45 µm Isopore membranes (Millipore, Germany), and DNA was extracted with CTAB. A region spanning *sxtA* was amplified with Phanta Max Super-Fidelity DNA Polymerase (Vazyme, China). Each 50 µL PCR contained 25 µL supplied 2× PCR buffer, 1 µL 10 mM dNTPs, 2 µL of each 10 µM primer, 50–400 ng DNA and 1 µL polymerase. Cycling was 95°C for 3 min; 40 cycles of 95°C for 15 s, 60°C for 15 s and 72°C for 45 s; and 72°C for 10 min. Primers were 5′-TGCAGCGCTGCTACTCCTACTACG-3′ and 5′-GGGTCCAGTAGATGTTGACGATGGG-3′.

Amplicons were purified with AMPure PB beads (PacBio, USA), converted to SMRTbell libraries with Template Prep Kit 1.0 (PacBio, USA), size-selected above 2 kb on BluePippin (Sage Science, USA), quantified with Qubit (Thermo Fisher Scientific, USA), checked on an Agilent 2100 Bioanalyzer (Agilent Technologies, USA) and sequenced on a PacBio Sequel II platform (PacBio, USA).

PacBio CCS v7.0.0 generated HiFi reads. BAM files were converted to FASTA with samtools (40) v0.1.19, aligned to the *sxtA* reference with pbmm2 (41) v1.10.0 using default parameters, and called for SNVs with Longshot (42) v0.4.3. Figures used Python 3.10, matplotlib v3.7, NumPy v1.23 and the Circos plugin in TBtools-II (43, 44) v2.357.

### Cas12a crRNA design and RNP assembly

crRNAs targeting *sxtA4* were designed with CHOPCHOP v3 (University of Bergen, Norway) (45) for the Cas12a 5′-TTTV-3′ PAM and ranked by predicted on-target efficiency. The selected targets were crRNA-site1, 5′-TGTMCAGGAGGAGGAACCYGC-3′, and crRNA-site2, 5′-AGGCCGCGCGGGGCCAAGATA-3′. Synthetic crRNAs were obtained from GenScript, China, and recombinant LbCas12a from Integrated DNA Technologies, USA. RNPs were assembled at a 1.2:1 crRNA:Cas12a molar ratio for 10–15 min at 37°C, kept on ice and used immediately.

Because spacer-dependent structure can affect Cas12a crRNA processing and cleavage (28, 46), each mature 42-nucleotide crRNA was modeled as the canonical LbCas12a handle 5′-UAAUUUCUACUAAGUGUAGAU-3′ plus its 21-nucleotide spacer. ViennaRNA Package v2.7.2 Python bindings (47) were run at 37°C with dangles=2, lonely pairs allowed, G-quadruplexes disabled, special hairpin parameters enabled and 1.021 M monovalent salt. Minimum-free-energy structures, partition-function base-pair probabilities and opening penalties (ΔG_open_ = −RT ln P(unpaired)) were calculated.

### In vitro Cas12a cleavage assays

*sxtA4* target fragments were amplified with Phanta Max Super-Fidelity DNA Polymerase (Vazyme, China) using the 50 µL reaction composition described for *sxtA* polymorphism analysis. Cycling was 95°C for 3 min; 35 cycles of 95°C for 15 s, 63°C for 15 s and 72°C for 10 s; and 72°C for 5 min. Site 1 primers were 5′-GTCTCCGAAGCTGTACGACGAC-3′ and 5′-GCTGCTCCGTGTCGTTGTG-3′; site 2 primers were 5′-GCGAGAGCGGGTTCCTCCT-3′ and 5′-GTGGTAGGTGTGGGGGCACC-3′.

Cas12a (600 ng) and crRNA (300 ng) were preincubated for 15 min at 37°C. Target PCR product (1–2 µL) was added to a 5 µL reaction containing 10 mM Mg^2+^ and incubated for 30 min at 37°C. Reactions were inactivated at 65°C for 5 min, mixed with 1 µL 10× loading buffer (Vazyme, China), separated on 1.5% agarose gels (Sangon Biotech, China) and imaged with a JS-680D system (P&Q Science & Technology, China).

Salinity assays used RNase-free water (Takara, Japan), natural seawater or 3% (w/v) NaCl artificial seawater, each with 10 mM MgCl_2_. crRNA-site1 was tested in the first two media and crRNA-site2 in all three; target-DNA-only controls and size markers were included. For UvrD assays, crRNA-site2 RNPs, 400 ng DNA, Tte UvrD helicase (New England Biolabs, USA) at 0, 0.003, 0.006, 0.012 or 0.018 µM, and equimolar ATP were incubated in 5 µL for 30 min at 37°C. Heat-inactivated products were loaded with 0.5 µL 10× buffer (Vazyme, China), resolved on 1.5% agarose gels and imaged as above.

### Microinjection and recovery

Injection, holding and transfer micropipettes were pulled from borosilicate capillaries (Sutter Instrument, USA, B100-75-10) with a P-2000 laser puller (Sutter Instrument, USA). Nanoinvis pipettes I-G075-50-M-01 had 50–100 nm tips (Nanoinvis, China), and Femtotips II with 500–800 nm tips (Calibre Scientific, USA) were also used. For 20–30 µm *A. catenella*, approximately 100 nm injection tips minimized damage; holding tips were one third to two thirds of cell diameter and transfer pipettes were larger than the cell. Commercial holding and transfer pipettes were Piezo Drill Tip ES and VacuTip II (Calibre Scientific, USA). Tips were gold-coated on a JEC-3000FC coater and imaged on a JSM-IT800 scanning electron microscope (both JEOL, Japan) at 5.0 kV, 5.7–6.5 mm working distance and 1 × 10^4^ to 4 × 10^4^ magnification.

Microinjection used a TransferMan 4r micromanipulator and FemtoJet 4i microinjector (Eppendorf, Germany), with solutions loaded through Microloader tips (Eppendorf, Germany). Pressure was 200–1,000 hPa for 15–60 s, delivering approximately 100 fL into the cytoplasm or nucleus; transient swelling indicated delivery, and low-toxicity fluorescence was used when feasible. Cells were transferred singly to 24-well plates with 2 mL sterile L1 medium, kept in darkness for 72 h at 24 ± 1°C, then returned to 18 ± 1°C under 12 h light and 12 h dark at 100 µmol photons m^−2^ s^−1^. Nuclear targeting was based on bright-field morphology and published *A. catenella* fine structure (48). Germination and viability were scored microscopically. Recovery conditions followed our previous Mg^2+^ microinjection study (49).

Tip-size controls delivered approximately 100 fL NaCl artificial seawater buffer containing 10 mM Mg^2+^ without RNPs through Nanoinvis or Femtotips II pipettes into the cytoplasm or nucleus. UvrD tolerance controls contained 0.003 or 0.012 µM Tte UvrD plus equimolar ATP without Cas12a RNPs. Editing mixtures contained 5, 30 or 1,200 nM Cas12a RNPs in RNase-free water (Takara, Japan), 0.012 µM Tte UvrD and equimolar ATP.

### Validation of *sxtA4* editing

Surviving lines were cultured as above. Ten-milliliter aliquots (approximately 1.2 × 10^4^ cells mL^−1^) were collected on 0.45 µm Isopore membranes (Millipore, Germany), and DNA was extracted by the modified CTAB protocol. *sxtA4* targets were amplified with Phanta Max Super-Fidelity DNA Polymerase (Vazyme, China) using the *in vitro* reaction and cycling conditions. Site 1 primers were 5′-GTCTCCGAAGCTGTACGACGAC-3′ and 5′-GCTGCTCCGTGTCGTTGTG-3′; site 2 primers were 5′-CGACATCACCTACGTGTGCGACG-3′ and 5′-TTCTCCGCGTAGTCCAGCCC-3′.

Products were Sanger sequenced by Sangon Biotech (Shanghai, China) and, after barcoding, sequenced on an Illumina NovaSeq 6000 platform (Illumina, USA) by Shanghai Personalbio Technology Co., Ltd. (Shanghai, China).

Quality-filtered reads were analyzed with CRISPR Dataview v2.5 (crispr-algae.us.ci) against wild-type data, background-corrected, classified as wild type, mutant-like or mutant, and summarized by indel length, position and repair signature. Junctions with 2–4-bp microhomology were MMEJ-like; target-disrupting junctions without microhomology were non-homologous end joining (NHEJ)-like or other. Repair-associated transcripts were retrieved using curated DNA-repair aliases.

### Phenotypic characterization

Wild-type and *sxtA4*-edited strains were grown in sterile L1 seawater medium with three cultures per strain, starting at approximately 1.5 × 10^3^ cells mL^−1^ and monitored for approximately 30 d. Lugol-fixed samples were counted at 100× with a BX53 inverted microscope (Olympus, Japan); live cells were examined at 1,000× on a BX53 upright microscope with differential interference contrast optics (Olympus, Japan).

Pigments were measured on days 1, 3, 5, 7, 9, 11, 13 and 15 using a modified protocol (50). Culture (100 mL) was filtered onto 25 mm GF/F filters (Whatman, UK) and stored at −80°C. Filters were homogenized in 1.3 mL 95% methanol with 100 µL 8′-apo-β,ψ-carotenal (750 µg L^−1^, Sigma, USA), sonicated on ice for 5 min, passed through 0.22 µm PTFE filters (Mosu, China), mixed 1:5 with Milli-Q water and analyzed on an E2695 HPLC system (Waters, USA) with a Symmetry C8 column (150 mm × 4.6 mm, 3.5 µm; Waters, USA). Solvents A and B were methanol:acetonitrile:aqueous pyridine (50:25:25) and methanol:acetonitrile:acetone (20:60:20), respectively (v/v/v; Sigma-Aldrich, USA). A 2998 diode array detector (Waters, USA) measured 440 nm absorbance; authentic standards (DHI Water & Environment, Denmark) and the internal standard were used for quantification.

For *sxtA4* expression, 150 mL cultures sampled on days 5, 9, 13 and 15 were pelleted at 2,000 × g for 5 min at 4°C, frozen in liquid nitrogen and ground with a JXFSTPRP-CLN cryogenic grinder (Jingxin, China). RNA extracted with a plant total RNA kit (Tiangen, China) was checked on 2% agarose gels in 1× TAE (150 V, 15 min) and quantified by NanoDrop 2000 (Thermo Fisher Scientific, USA). Samples with OD_260/280_ of 1.8–2.1 were reverse-transcribed from 500 ng RNA with HiScript III RT SuperMix for qPCR plus gDNA Wiper (Vazyme, China). qPCR used the *sxtA4* conditions above, and Ct-derived copy number was normalized per cell.

Paralytic shellfish toxins were quantified by LC-MS/MS (51). Certified reference materials for saxitoxin and analogues were from the National Research Council, Canada. On days 1, 3, 5, 7, 9, 11, 13 and 15, 200 mL per replicate was filtered onto 47 mm GF/C glass-fiber filters (Whatman, UK), stored at −20°C, extracted with 3 mL 0.05 M acetic acid, cleaned with LC-18 (Sigma-Aldrich, USA) and graphitized carbon black SPE cartridges (NanoChrom Technologies, China), and passed through 0.22 µm PTFE membranes (Mosu, China). A Q-Trap 4500 mass spectrometer with electrospray ionization (AB SCIEX, USA) coupled to an Ultimate 3000 HPLC system (Thermo Fisher, USA) used a TSK-gel Amide-80 column (250 mm × 2.0 mm, 5 µm; Tosoh Bioscience) at 30°C (52). Mobile phases were 50 mM formic acid (Macklin, China) in water (A) and 95% acetonitrile with 50 mM formic acid (B); the gradient decreased from 80% to 30% B over 30 min at 0.2 mL min^−1^. Multiple reaction monitoring and certified reference material standards were used; the saxitoxin detection limit was 0.05 nM.

### Identification and phylogenetic analysis of NHEJ proteins

Candidate NHEJ proteins were compiled from well-represented dinoflagellate transcriptomes for DNA ligase 4 (LIG4), Ku70/XRCC6, Ku80/XRCC5 and DNA-dependent protein kinase catalytic subunit (PRKDC), with animal and plant homologues as outgroups. Separate maximum-likelihood trees used a general time-reversible model with gamma-distributed rate variation. For each family, *K. veneficum* or *A. carterae* representatives from DinoSL-primed cDNA libraries supported dinoflagellate sequence origin (53, 54).

Representative full-length proteins were analyzed with InterProScan for conserved domains and domain architecture (55). Selected dinoflagellate and model-organism homologues were predicted with AlphaFold 3 (56), then superposed and visualized with the RCSB PDB Mol* viewer to compare overall fold similarity qualitatively.

## Supporting information

Dataset S1. Source data for Fig. 1

Dataset S2. Source data for Fig. 2

Dataset S3. Source data for Fig. 3

Dataset S4. Source data for Fig. 4

Dataset S5. Source data for Fig. S1

Dataset S6. Source data for Fig. S2

Dataset S7. Uncropped gel image underlying Fig. 1D

Dataset S8. Uncropped gel image underlying Fig. 2E

Dataset S9. Uncropped gel image underlying Fig. S1G

## Statistical analysis

Analyses used Python 3.11.3, SciPy 1.10.0 and statsmodels 0.13.5. Data are mean ± s.d. unless stated otherwise. Two groups were compared with two-sided independent-samples Student’s or Welch’s t-tests, as appropriate; three or more groups used one-way ANOVA with Tukey’s honestly significant difference test. Linear regression was used for qPCR standards and growth rates. Technical qPCR replicates were averaged within biological samples, and transcript abundance was log_10_-transformed before testing. Holm correction controlled family-wise error for time-point and gene-wise comparisons; otherwise, nominal *P* values are reported. All applicable tests were two-sided, and *P* < 0.05 or the stated adjusted threshold defined significance.

## Acknowledgments

We would like to thank Prof. Zhou (M.Z.) at the Institute of Oceanology, Chinese Academy of Sciences (IOCAS), for providing the research platform and academic consultation, as well as for encouragement and invaluable support during this work. We also thank Prof. Lei (A.L.), Prof. Wang (J.W.) and Dr. Guo (C.G.) at Shenzhen University for providing academic support to the first author. We thank Dr. Chai (Z.C.) for assistance with microscopic observations and the Public Technology Center of IOCAS for providing scanning electron microscopy services.

This work was supported by the National Key R&D Programs of the Ministry of Science and Technology of China (grant nos. 2023YFE0106200 and 2022YFC3105200) and the Taishan Scholarship (to R.Y.); the Gordon and Betty Moore Foundation (grant no. 4980.01; to S.L.); and the Shandong Provincial Natural Science Foundation (grant no. ZR2023QD132), the China Postdoctoral Science Foundation (grant no. 2023M733523), and the Qingdao Postdoctoral Applied Research Project (grant no. QDBSH20230202008; to Z.C.).

## Author contributions

Conceptualization: Zhenfan Chen, Rencheng Yu; Methodology: Zhenfan Chen, Senjie Lin, Rencheng Yu; Investigation: Chang Guo, Jinxiu Wang, Zhuoru Lin, Chang Xu, Wenjiao Tang, Alexander Francoeur, Qiyu Zhao, Qi Li, Yuming Huang; Microinjection: Zhenfan Chen; Visualization: Zhenfan Chen, Zhuoru Lin, Jinxiu Wang, Chang Xu, Alexander Francoeur, Bo Zhao; Funding acquisition: Zhenfan Chen, Rencheng Yu; Project administration: Rencheng Yu; Supervision: Fanzhou Kong, Qingchun Zhang, Tian Yan, Senjie Lin, Rencheng Yu; Writing-original draft: Zhenfan Chen; Writing-review and editing: Zhenfan Chen, Senjie Lin, Zhuoru Lin, Jinxiu Wang, Rencheng Yu.

## Use of Artificial Intelligence

During preparation of this work, the authors used DeepSeek V4 Flash and ChatGPT 5.5 to assist with English-language editing and to generate and refine reproducible Python scripts for statistical analyses. These tools were not used to generate experimental data or determine scientific conclusions.

## Data, Materials, and Software Availability

Raw sequencing datasets comprising PacBio HiFi long-read sequences used for *sxtA* target mapping and Illumina amplicon-sequencing reads used to validate editing in edited and wild-type strains have been deposited in the NCBI Sequence Read Archive under accession number PRJNA1477206. Source data underlying the quantitative panels are provided as Datasets S1–S6. Uncropped gel documentation for Fig. 1D, Fig. 2E, and Fig. S1G is provided as Datasets S7–S9. Edited *Alexandrium catenella* strains generated in this work are available from the corresponding author upon reasonable request, subject to applicable institutional and biosafety requirements.

The Python scripts used to generate the data-driven figures and statistical outputs are publicly available on GitHub at https://github.com/zfchen-sci/dinoflagellate-crispr-figure-code. The scripts use the source-data Excel workbooks provided with this article to reproduce those figures and statistical results.

## Supporting Information

The supporting information contains Figs. S1–S5, Table S1, and legends for Movie S1 and Datasets S1–S9; the movie and datasets are supplied separately.

