## Supporting Information for "Helicase-assisted CRISPR editing of a giant dinoflagellate genome establishes *sxtA4* as required for saxitoxin synthesis"

**Senjie Lin** senjie.lin@uconn.edu

**Rencheng Yu** rcyu@qdio.ac.cn


#### Contents


Figures S1–S5 ... 2–6

Table S1 ... 7

Legend for Movie S1 ... 8

Legends for Datasets S1–S9 ... 8


#### Separate files

Movie S1 and Datasets S1–S9

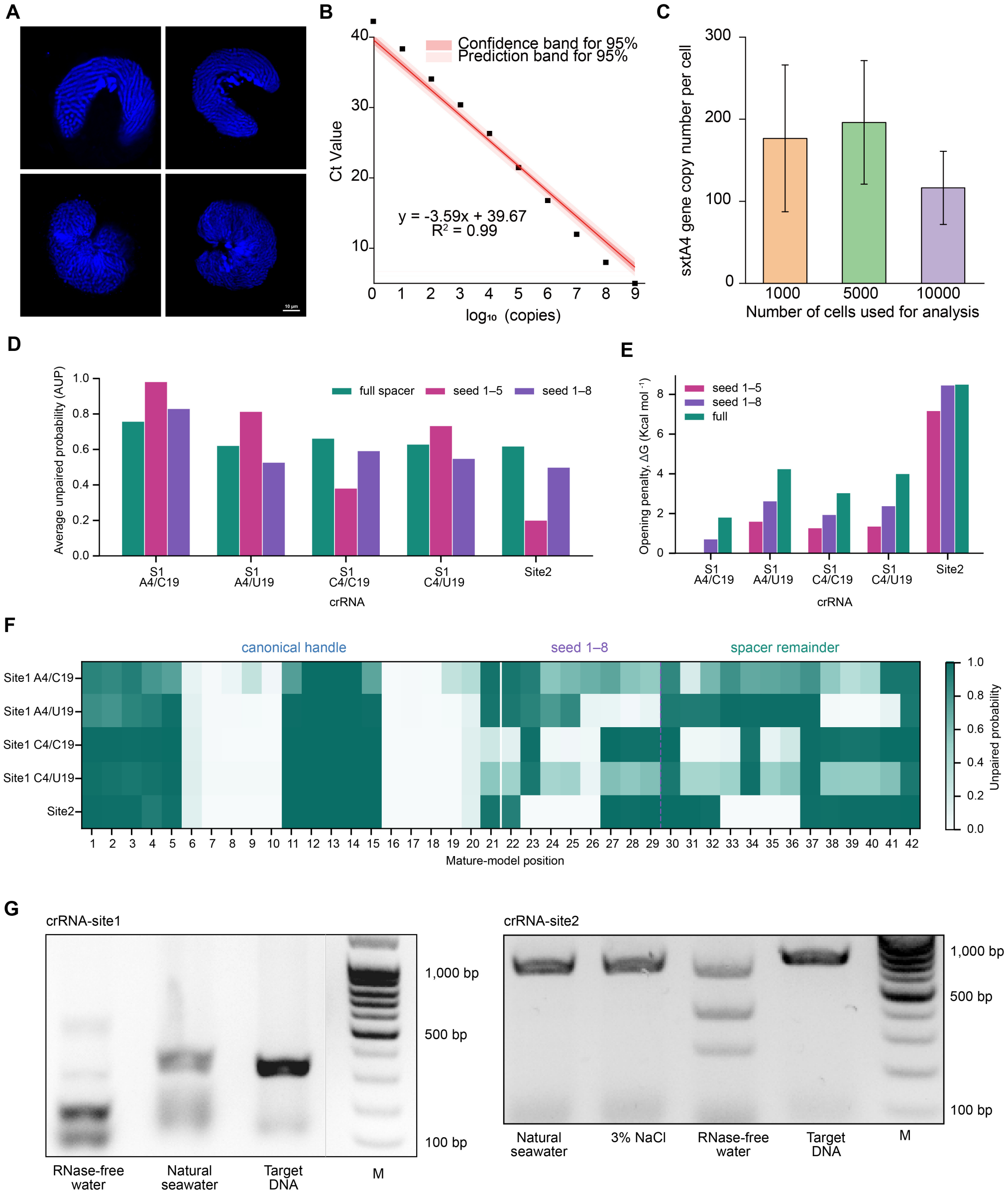


**Fig. S1. Genomic features, predicted crRNA accessibility and salinity-dependent *in vitro* cleavage.** **A**, DAPI fluorescence images of *A. catenella* cells after expansion microscopy, revealing numerous condensed chromosome-like structures in the nucleus. Cells were expanded approximately threefold. Scale bar, 10 μm. **B**, qPCR calibration curve for *sxtA4* copy-number estimation. Shaded regions indicate 95% confidence and prediction bands. **C**, Estimated *sxtA4* gene copy number per cell using 1,000, 5,000 or 10,000 cells. Bars show mean ± s.d. **D**, Average unpaired probability for the full spacer, seed positions 1–5 and seed positions 1–8 in the four crRNA-site1 sequence expansions and crRNA-site2. **E**, Opening penalties calculated from segment-unpaired probabilities for the indicated spacer windows. **F**, Per-position unpaired-probability heat map for the same 42-nucleotide mature free-crRNA models. **G**, Salinity comparison of Cas12a RNP cleavage. crRNA-site2 was tested in natural seawater, 3% (w/v) NaCl artificial seawater and RNase-free water (Takara, Japan). crRNA-site1 was tested in RNase-free water and natural seawater. All reaction media contained 10 mM $MgCl_2$. Target DNA without RNP and molecular size markers are shown. For crRNA-site1, the first three lanes were contiguous, and the marker lane was taken from a nonadjacent region of the same gel. The splice is indicated by a pale-gray seam. Predictions in D–F describe free RNA and do not include Cas12a, target DNA, $Mg^{2+}$ or chemical modifications. Source data are provided.

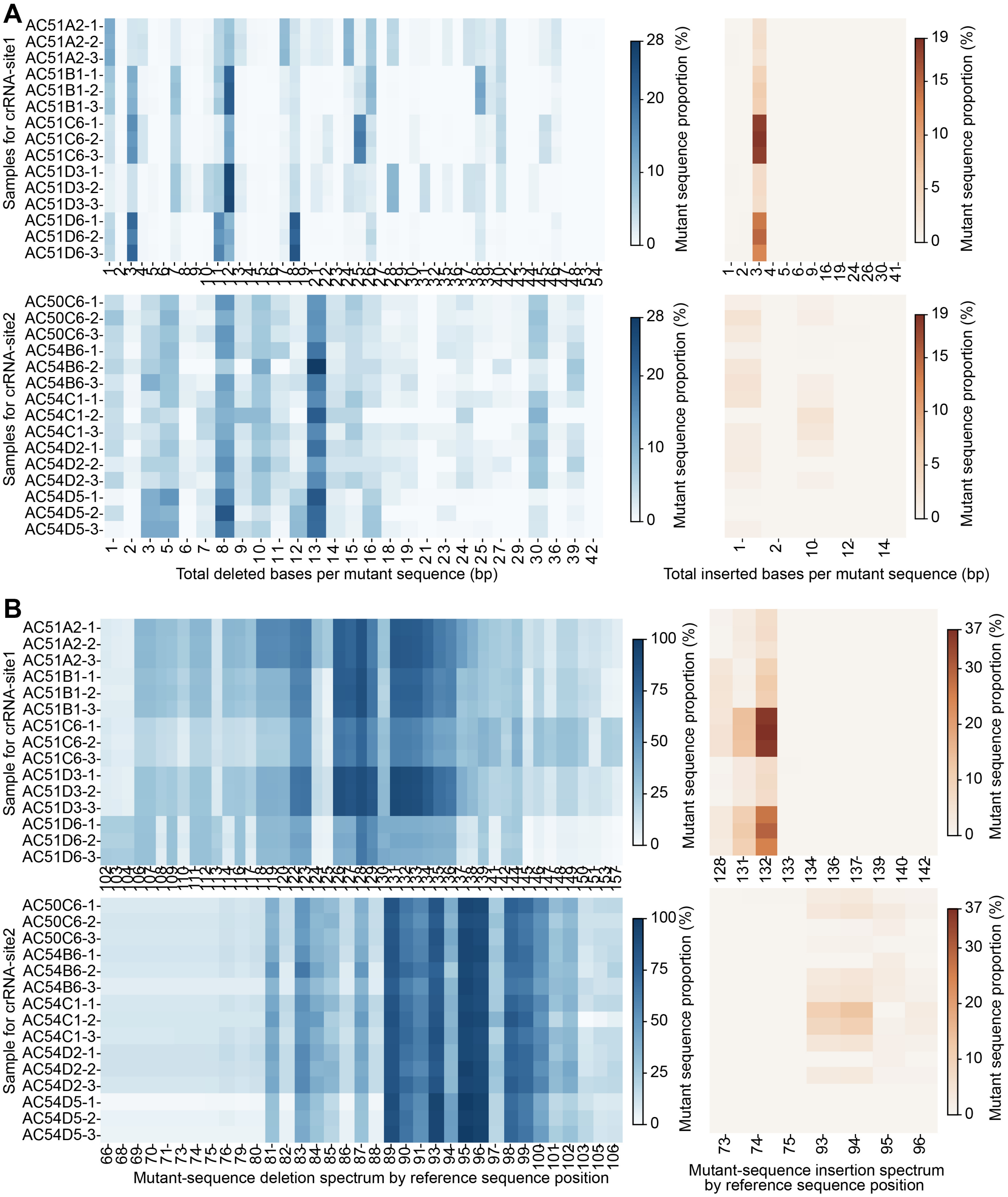


**Fig. S2. Deletion and insertion spectra around the two *sxtA4* target sites.** **A**, Heat maps showing the proportion of mutant sequences grouped by total deleted or inserted bases per mutant sequence for crRNA-site1 and crRNA-site2 samples. **B**, Heat maps showing deletion and insertion spectra by reference sequence position around crRNA-site1 and crRNA-site2. Values indicate the percentage of mutant reads in each sample affected at the indicated deletion length, insertion length or reference position. Source data are provided.

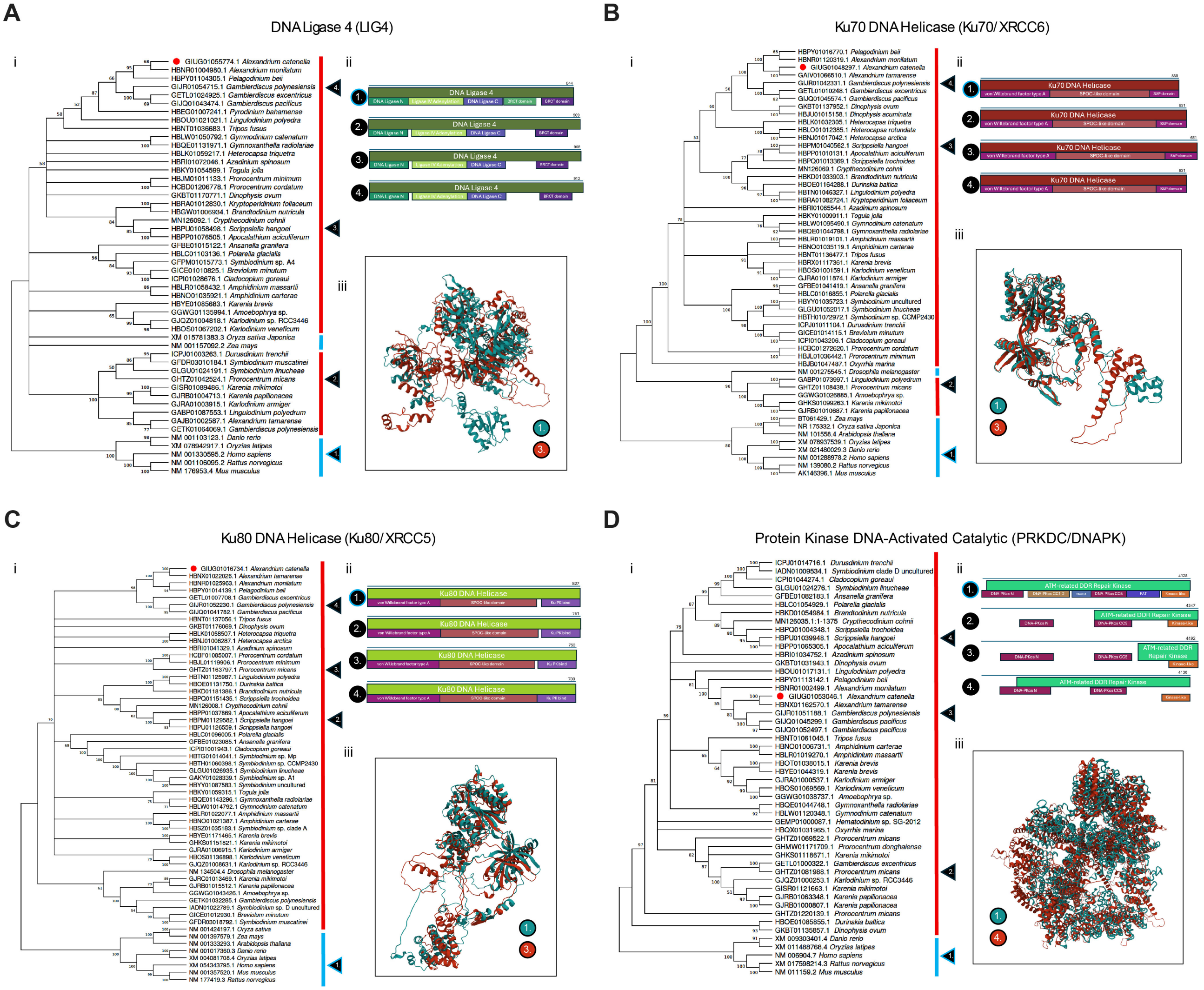


**Fig. S3. Phylogenetic, domain and structural analyses of core NHEJ factors in dinoflagellates.** Essential NHEJ genes LIG4 (A), Ku70 (B), Ku80 (C), and PRKDC (D) are ubiquitously found in well-represented dinoflagellate transcriptomes and have high similarity to those in model organisms. i. Maximum likelihood tree inferred using GTR with gamma distribution of NHEJ proteins in dinoflagellates. Model animal and plant sequences are included as outgroups. Among the dinoflagellate sequences, LIG4, Ku70, Ku80, and PRKDC from *Karlodinium veneficum* or *Amphidinium carterae* were retrieved from cDNA libraries constructed using dinoflagellate spliced leader (DinoSL) as the 5′ primer, verifying that sequences in the dinoflagellate clades are genuine dinoflagellate genes. Dinoflagellate genes are grouped in red and model species in blue. *Alexandrium catenella* is marked with a red circle. Bootstrap values of greater than 50 are shown. ii. Functional domains identified with InterProScan from representative full-length sequences included in the tree (i) show similar gene architecture between dinoflagellates and model organisms. iii. Structural predictions made with AlphaFold 3 show structural similarities between dinoflagellates and model organisms. The AlphaFold 3 computed structures were compared to predicted model structures using the PDB Mol* 3D viewer.

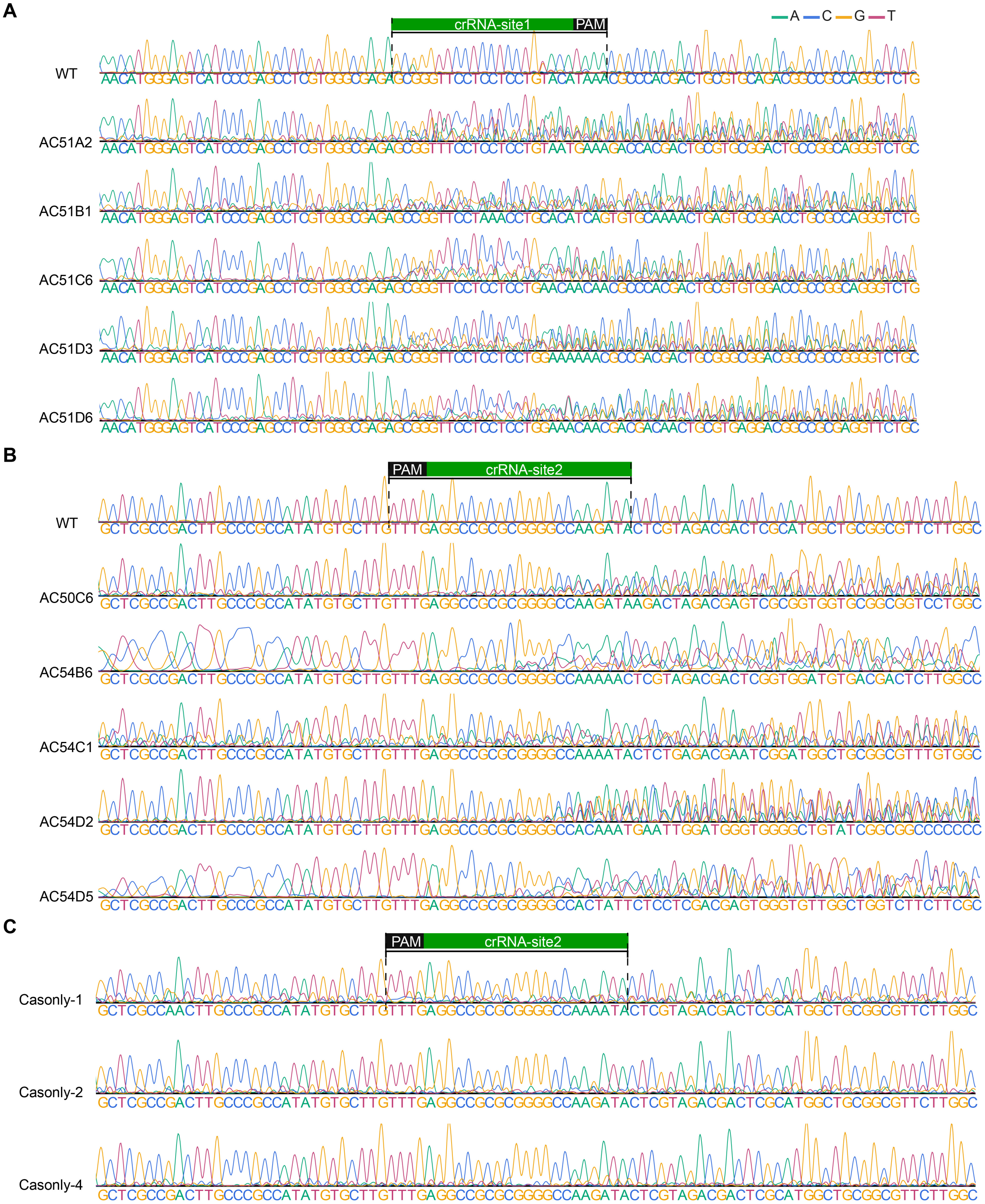


**Fig. S4. Sanger chromatograms validate target region disruption in independently recovered *sxtA4*-edited lineages.** **A,B**, Sanger chromatograms spanning the PAM and crRNA target intervals for wild-type cells and independently recovered lineages edited at crRNA-site1 (A) or crRNA-site2 (B). The PAM and crRNA regions are indicated above the traces. Edited lineages show target-centered mixed sequence signals at both sites. **C**, Sanger chromatograms for Cas12a-only control cells at the crRNA-site2 region. These controls retain wild-type-like sequence traces and do not show comparable target-associated disruption. **A, C**, G and T traces are color coded as indicated.

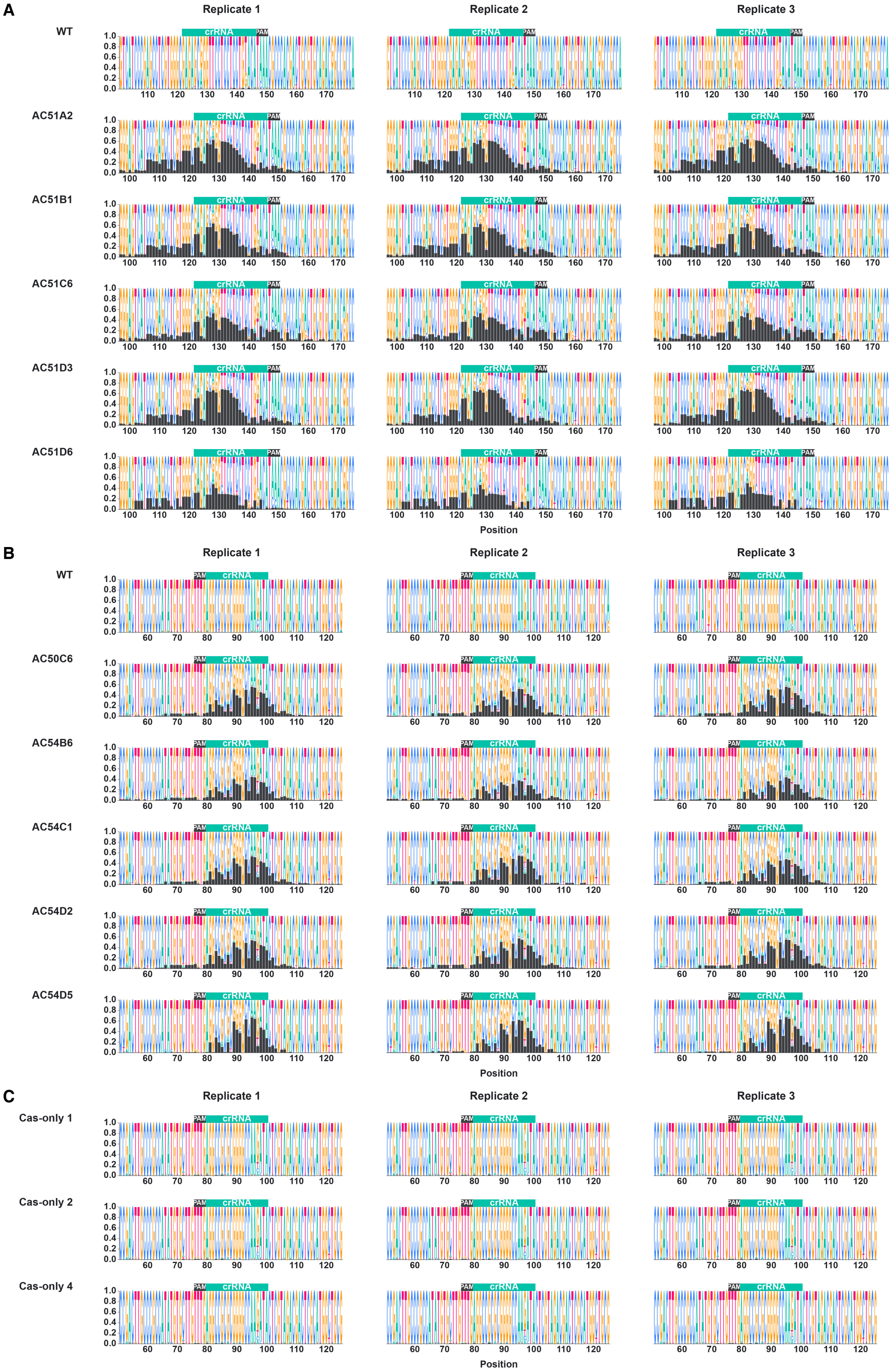


**Fig. S5. Sequence logo profiles confirm target-centered disruption after *sxtA4* editing. A,B**, Per-replicate sequence logo profiles spanning crRNA-site1 (A) and crRNA-site2 (B) in wild-type cells and independently recovered edited lineages. PAM and crRNA intervals are annotated above each profile. Edited lineages show target-centered sequence disruption across independent measurements. **C**, Cas12a-only controls at the crRNA-site2 region retain wild-type-like sequence profiles.

### Table S1. WT-background corrected editing efficiency and sequence composition.

| Target site | Group | Type | *n* | WT/background (%) | Mutant-like (%) | Putative mutant (%) | WT background used (%) | Corrected editing (%) | Corrected mutant in normalized composition (%) |
|---|---|---|---|---|---|---|---|---|---|
| WT crRNA-site1 | WT | background control | 3 | 72.71 ± 0.39 | 21.89 ± 0.25 | 5.36 ± 0.06 | 5.36 | NA | NA |
| crRNA-site1 | AC51A2 | mutant strain | 3 | 15.58 ± 0.15 | 14.82 ± 0.55 | 74.96 ± 0.67 | 5.36 | 69.61 ± 0.67 | 69.60 ± 0.67 |
| crRNA-site1 | AC51B1 | mutant strain | 3 | 20.10 ± 0.68 | 12.16 ± 0.27 | 73.08 ± 0.93 | 5.36 | 67.73 ± 0.93 | 67.74 ± 0.95 |
| crRNA-site1 | AC51C6 | mutant strain | 3 | 18.00 ± 0.37 | 14.79 ± 0.28 | 72.58 ± 0.59 | 5.36 | 67.23 ± 0.59 | 67.21 ± 0.60 |
| crRNA-site1 | AC51D3 | mutant strain | 3 | 17.93 ± 0.38 | 11.01 ± 0.36 | 76.41 ± 0.58 | 5.36 | 71.06 ± 0.58 | 71.06 ± 0.55 |
| crRNA-site1 | AC51D6 | mutant strain | 3 | 13.53 ± 0.80 | 18.56 ± 1.69 | 73.26 ± 2.46 | 5.36 | 67.91 ± 2.46 | 67.91 ± 2.48 |
| WT crRNA-site2 | WT | background control | 3 | 96.77 ± 2.46 | 1.64 ± 0.63 | 1.57 ± 1.88 | 1.57 | NA | NA |
| crRNA-site2 | AC50C6 | mutant strain | 3 | 30.30 ± 0.58 | 10.83 ± 1.09 | 60.45 ± 0.52 | 1.57 | 58.88 ± 0.52 | 58.88 ± 0.52 |
| crRNA-site2 | AC54B6 | mutant strain | 3 | 43.08 ± 1.90 | 12.88 ± 2.03 | 45.61 ± 3.35 | 1.57 | 44.04 ± 3.35 | 44.04 ± 3.35 |
| crRNA-site2 | AC54C1 | mutant strain | 3 | 35.66 ± 2.50 | 8.98 ± 4.24 | 56.93 ± 3.41 | 1.57 | 55.36 ± 3.41 | 55.36 ± 3.41 |
| crRNA-site2 | AC54D2 | mutant strain | 3 | 32.74 ± 0.34 | 9.23 ± 0.39 | 59.61 ± 0.48 | 1.57 | 58.04 ± 0.48 | 58.03 ± 0.48 |
| crRNA-site2 | AC54D5 | mutant strain | 3 | 19.17 ± 2.37 | 15.83 ± 2.19 | 66.58 ± 1.71 | 1.57 | 65.00 ± 1.71 | 65.01 ± 1.71 |
| Cas12a-only site2 | Cas-only 1 | Cas-only control | 3 | 87.61 ± 0.06 | 8.31 ± 0.18 | 3.94 ± 0.16 | NA | NA | NA |
| Cas12a-only site2 | Cas-only 2 | Cas-only control | 3 | 87.89 ± 0.24 | 8.21 ± 0.25 | 3.98 ± 0.02 | NA | NA | NA |
| Cas12a-only site2 | Cas-only 4 | Cas-only control | 3 | 88.12 ± 0.11 | 8.10 ± 0.23 | 3.79 ± 0.20 | NA | NA | NA |

Values are mean ± s.d. WT rows are retained as background controls and are not interpreted as editing efficiency. Mutant-like sequences were defined as reads containing at least one single-nucleotide polymorphism (≥1 SNP) relative to the corresponding crRNA target sequence. Corrected editing was calculated as the percentage of putative mutant sequences minus the mean percentage in matched WT controls. Results accompany Fig. 3H–J.

### Supplementary movie

**Movie S1.** Microinjection of *Alexandrium catenella* cells. Representative recording of microinjection, accompanying the observations presented in Fig. 2B,C.

### Legends for Datasets S1 to S9

**Dataset S1.** Source data for Fig. 1.

**Dataset S2.** Source data for Fig. 2.

**Dataset S3.** Source data for Fig. 3.

**Dataset S4.** Source data for Fig. 4.

**Dataset S5.** Source data for Fig. S1.

**Dataset S6.** Source data for Fig. S2.

**Dataset S7.** Uncropped gel image underlying Fig. 1D.

**Dataset S8.** Uncropped gel image underlying Fig. 2E.

**Dataset S9.** Uncropped gel image underlying Fig. S1G.
