## Supplementary material for "Helicase-assisted CRISPR editing of a giant dinoflagellate genome establishes *sxtA4* as required for saxitoxin synthesis": Dataset S7. Uncropped gel image underlying Fig. 1D

### Fig. 1D - original uncropped gel

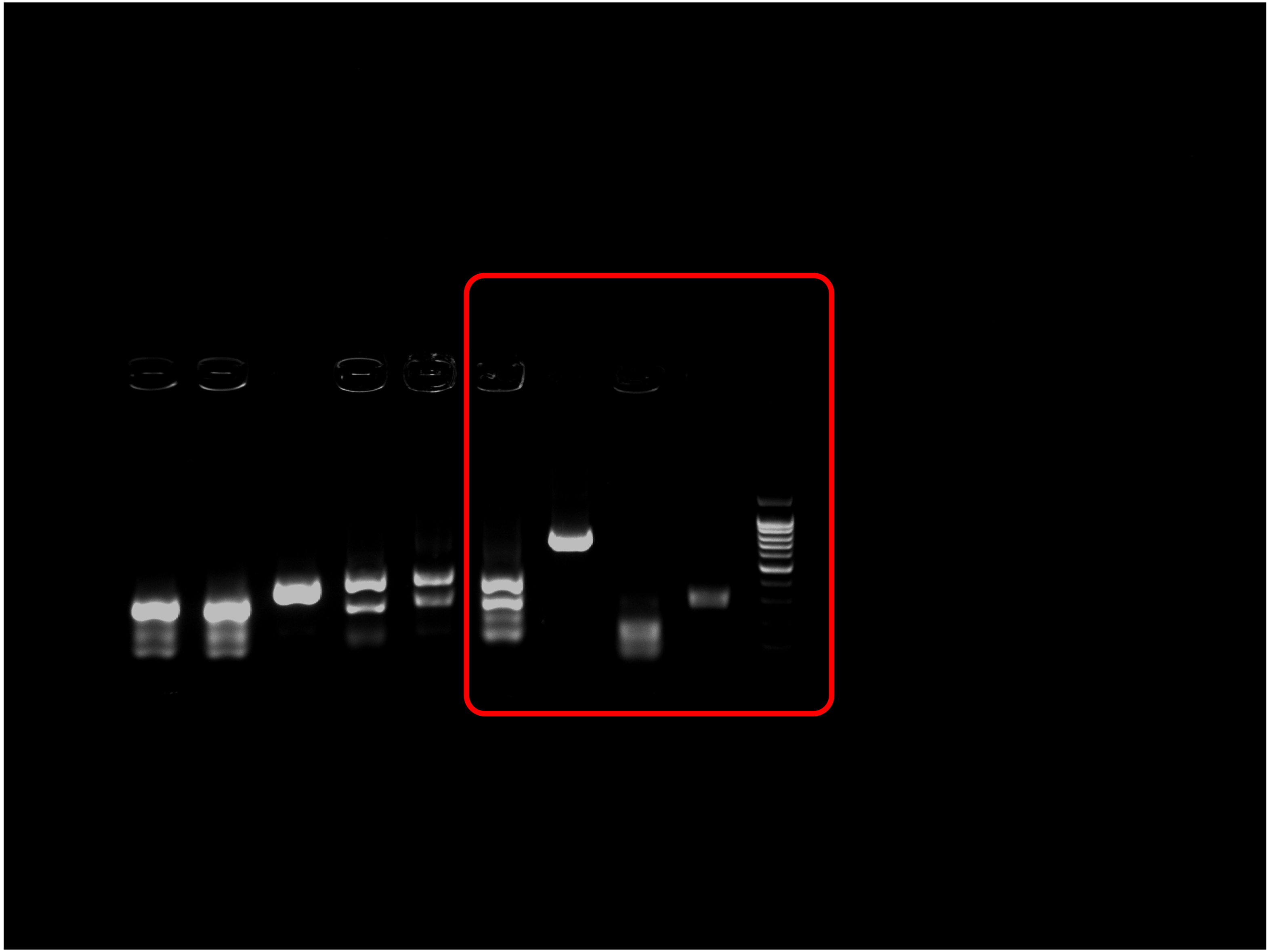

Red outline marks the source lanes shown in Fig. 1D. The panel was cropped, grayscale-inverted and tonally adjusted.
