## Supplementary material for "Helicase-assisted CRISPR editing of a giant dinoflagellate genome establishes *sxtA4* as required for saxitoxin synthesis": Dataset S8. Uncropped gel image underlying Fig. 2E

### Fig. 2E - original uncropped gel

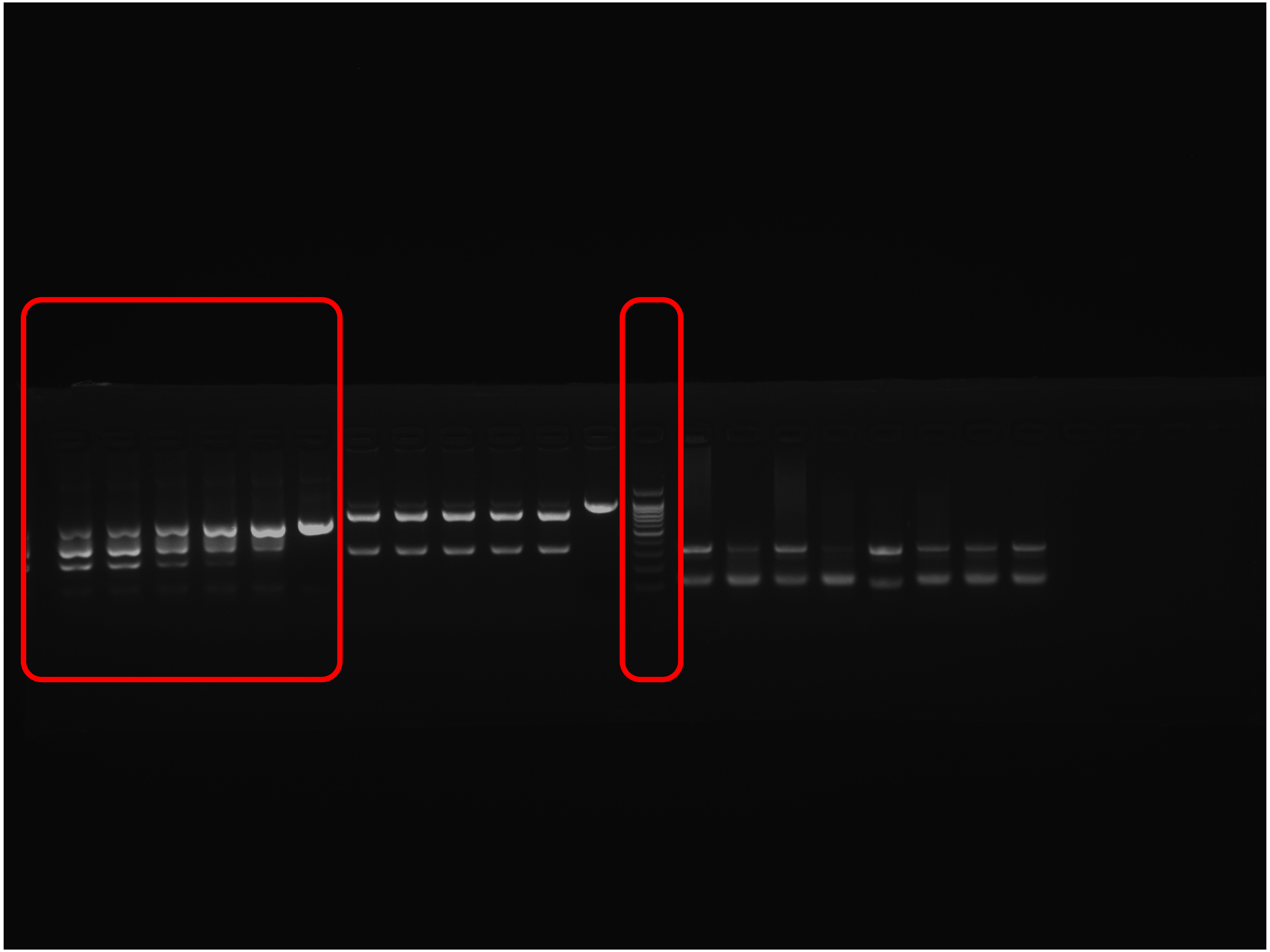

Red outlines mark original lanes 1–6 and the nonadjacent marker used in Fig. 2E. The manuscript panel combines the contiguous lanes 1–6 with the marker from the same gel, shown with grayscale inversion and tonal adjustment.
