## Supplementary material for "Helicase-assisted CRISPR editing of a giant dinoflagellate genome establishes *sxtA4* as required for saxitoxin synthesis": Dataset S9. Uncropped gel image underlying Fig. S1G

### Supplementary Fig. S1G - crRNA-site1 original gel

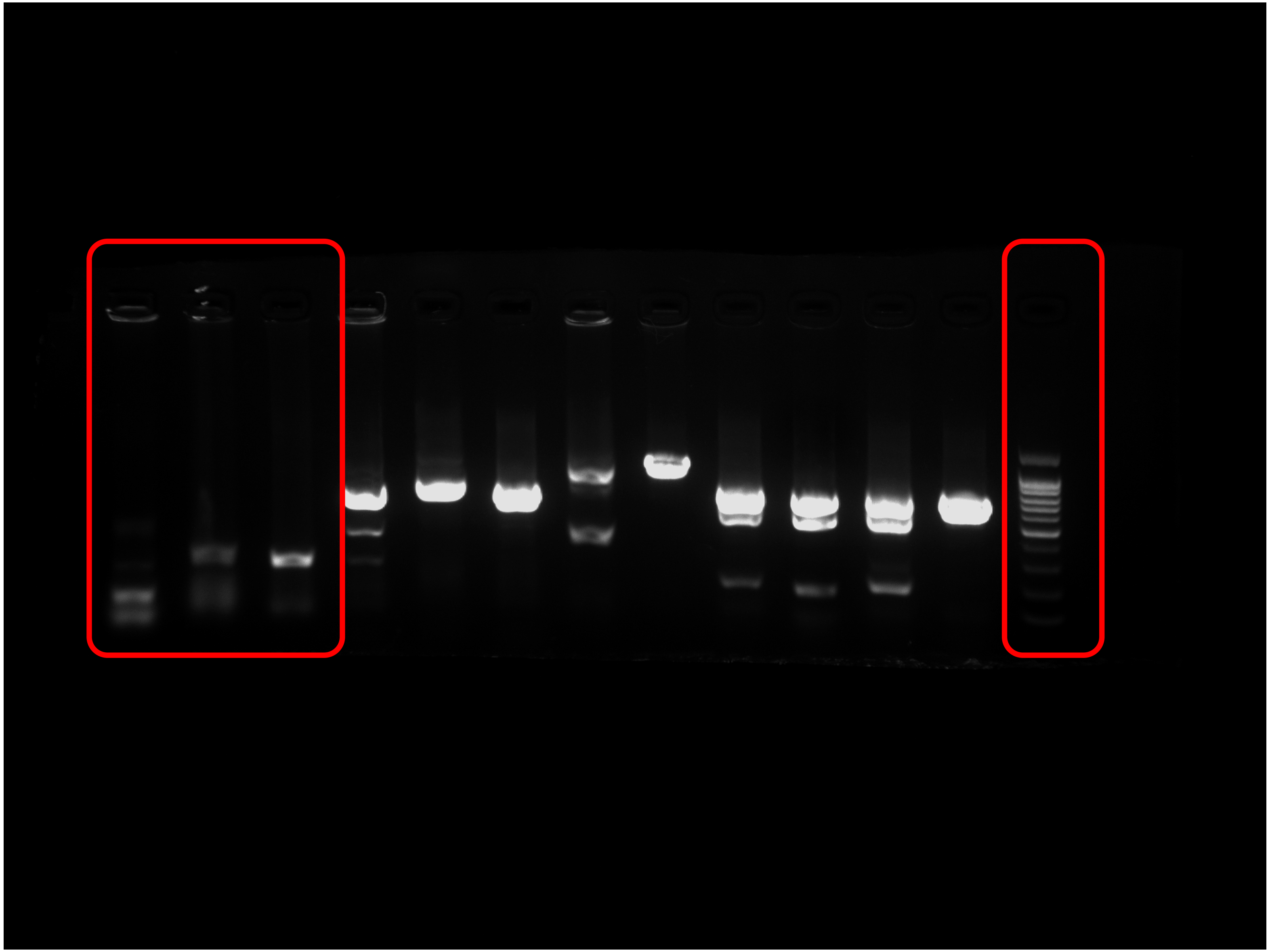

Red outlines mark original lanes 1–3 and the nonadjacent rightmost marker used in Supplementary Fig. S1G.

### Supplementary Fig. S1G - crRNA-site2 original gel

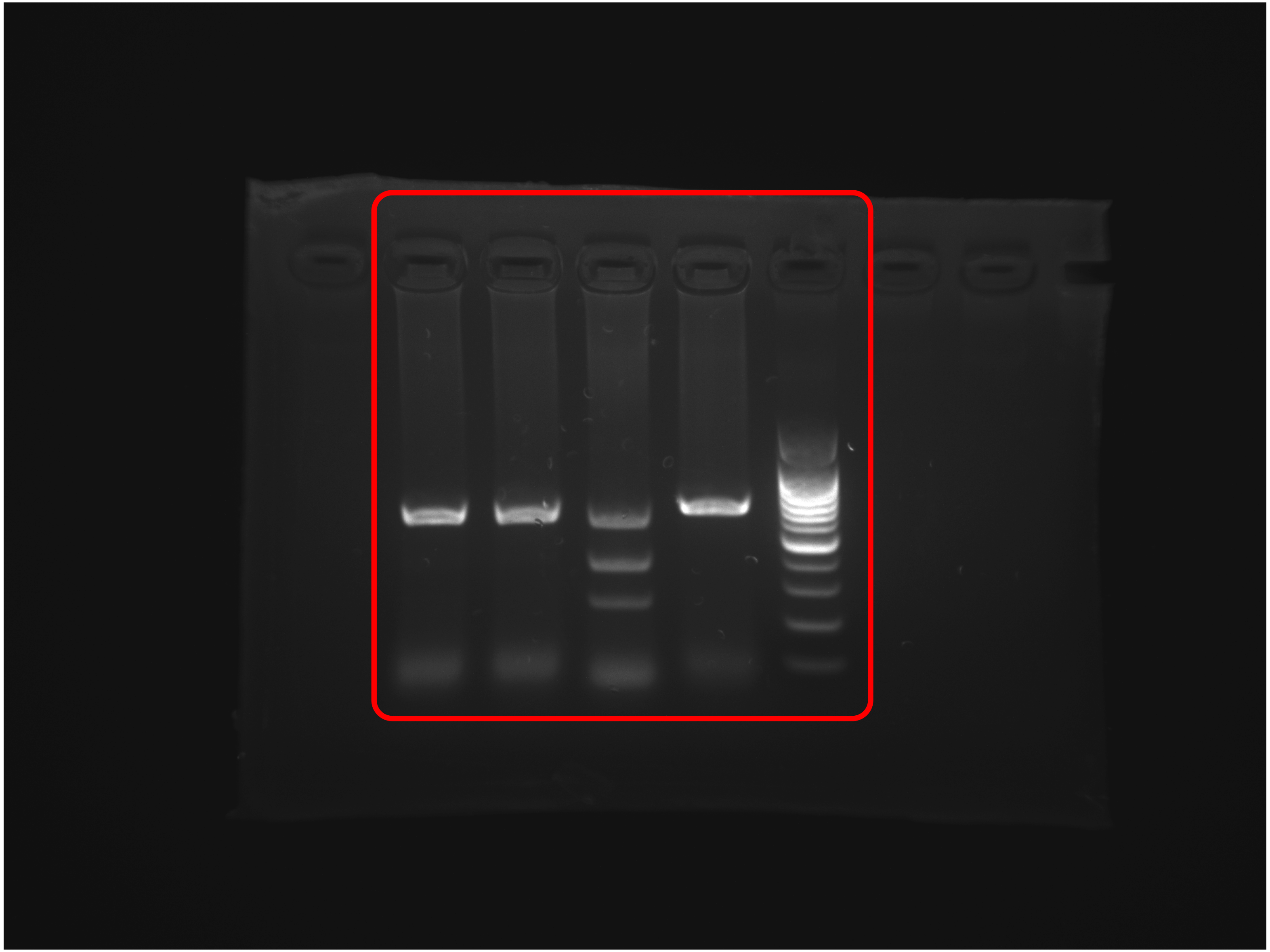

Red outline marks original lanes 1–5 used in Supplementary Fig. S1G.
